# Brain Structural Correlates of Social Isolation and Loneliness: A Dual-Cohort Study of 40,000 Individuals in the UK and Japan

**DOI:** 10.64898/2026.12.03.771273

**Authors:** Kazuki Yoshida, Ryuta Aoki, Tasuku Igarashi, Shunji Mugikura, Ayahito Ito

**Author notes:** Kazuki Yoshida, Faculty of Health Sciences, Hokkaido University, Sapporo, 060-0812, Japan., Ayahito Ito, Graduate School of Education, Tohoku University, Sendai, 980-8576, Japan.

## Abstract

Whether social isolation and loneliness have distinct brain structural correlates remains unclear, particularly across cultures, as neurobiological evidence is predominantly Western. We examined gray matter correlates in the UK Biobank (UKB; n = 33,878) and Japanese Tohoku Medical Megabank (ToMMo; n = 6,587) using machine-learning classification and brain-age estimation, with smoking as a positive control. In UKB, age- and sex-adjusted gray matter features classified social isolation slightly above chance (AUC = 0.536), but not loneliness (AUC = 0.490). Social isolation was associated with higher brain-age delta (β = 0.169 years), replicated using a ToMMo-trained model (β = 0.214 years); loneliness was not. In ToMMo, neither measure was associated with brain-age delta. Smoking-related effects in both cohorts supported pipeline sensitivity. Associations were small and showed limited cross-cohort consistency. Testing whether they differ across cultures requires non-Western neuroimaging biobanks with tens of thousands of participants.

## Introduction

Social connections are a fundamental necessity for human survival, and health and well-being are significantly enhanced by positive social relationships.^1,2^ In this context, social isolation and loneliness have been recognized as significant global public health challenges. Cumulative evidence demonstrates that both social isolation and loneliness are associated with increased mortality rates from heart disease, cancer, and other causes of death.^3^ In addition, both have been associated with differences in brain structure and function, with potentially serious consequences for interpersonal behavior and mental health.^4–10^ Although these adverse effects are well documented, the neurobiological distinctions between social isolation and loneliness remain poorly understood. Moreover, most of this neurobiological evidence comes from Western populations, and large-scale neuroimaging resources from non-Western populations remain scarce^11^. Because the experience of social isolation and loneliness, and the ways they are assessed, may differ across cultures,^12,13^ it is unclear whether findings from Western cohorts generalize to other populations. To address these questions, we leveraged two large-scale datasets from the Tohoku Medical Megabank (ToMMo) and UK Biobank (UKB) and applied machine learning techniques to investigate how these two phenomena are differentially associated with brain structure.

Social isolation and loneliness are clearly distinguishable in a psychological context. Social isolation refers to an objective state characterized by a lack of social relationships (such as having few groups to belong to and limited social contact). In contrast, loneliness is a subjective emotional experience characterized by distress arising from the discrepancy between desired social relationships and actual social connections.^14,15^ In fact, the behavioral correlation between social isolation and loneliness is small to moderate (r ≈ 0.4),^16,17^ and these findings support the idea that the two cover different aspects of social relationships.

Although social isolation and loneliness are distinct concepts that partially overlap, their effects on brain structures have been investigated separately. Previous methodologically comparable studies examined the structural correlates of loneliness and perceived lack of peer support, but not social isolation.^18–20^ These studies reported an association between loneliness and the default mode network (DMN), with regional volume differences in the inferior temporal gyrus (ITG), posterior superior temporal sulcus (pSTS), temporoparietal junction (TPJ), inferior parietal lobule (IPL), intraventricular gyrus (IVG), retrosplenial cortex (RSP), fusiform gyrus (FG), dorsal anterior cingulate cortex (dACC), and dorsolateral prefrontal cortex (dlPFC).^19^ In contrast, a lack of peer support was strongly associated with the salience network (SN), showing volume changes in areas such as the dlPFC, TPJ, anterior cingulate cortex (ACC), mid-cingulate cortex (MCC), supplementary motor area (SMA), insula, and orbitofrontal cortex (OFC).^20^ Furthermore, changes in the volume of subcortical structures, such as the hippocampus and amygdala, have also been reported.^8,21,22^ These studies used the same sample (UK Biobank) and analysis model (the hierarchical Bayesian model). The regions showing volume changes were consistent with the results of a neuroimaging meta-analysis that attempted to identify a common brain network for extensive social interactions, highlighting the involvement of the DMN and the salience network.^23^ However, the distinct neuroanatomical signatures of social isolation and loneliness remain poorly understood. One critical limitation is the overreliance on datasets from Western countries. Given that social behavior is fundamentally shaped by cultural differences such as individualism and collectivism,^12^ it is important to examine whether existing findings generalize beyond Western populations. Furthermore, to the best of our knowledge, no study has tested whether predictive models based on structural brain information generalize across cohorts from different cultural backgrounds. We therefore set out to compare the structural brain correlates of social isolation and loneliness between a Western cohort, the UKB, and a non-Western cohort, the Japanese ToMMo, and to test whether models trained in one cohort generalize to the other.

We also aimed to elucidate the effects of social isolation and loneliness on brain age. Recent studies have linked social disadvantage, including lower education and poverty, to accelerated aging and have identified biological correlates of social isolation and loneliness.^24,25^ To understand the impact of deficits in social relationships on brain aging, brain age can be estimated using measures such as brain volume and cortical thickness. Various estimation methods and models exist,^26^ and the estimated brain age is used as an indicator of brain health. Research has investigated its association with functional decline related to an increased risk of Alzheimer’s disease and mortality as well as its connection to loneliness and isolation.^27–29^ This method allows the investigation of the effects of loneliness and isolation on brain health, whether they occur individually or together. From this perspective, it is unclear whether loneliness and isolation have similar effects on estimated brain age across large-scale databases from different countries.

This study addressed two questions: whether social isolation and loneliness are associated with brain structure in the same way, and whether these associations generalize across the two cohorts. First, we examined the association between regional brain volumes and social isolation and loneliness at two levels. At the group level, we identified the brain regions associated with each condition using Elastic Net models. At the individual level, we tested how well these models discriminate individuals with social isolation or loneliness, both within each cohort and when a model trained in one cohort was applied to the other. Distinguishing these two levels is important, because brain–behavior associations that are detectable in large samples can be too small to predict individual outcomes. Cortical volumes based on the Destrieux atlas and subcortical volumes based on the automated subcortical segmentation (aseg) atlas were used in these analyses. Second, we directly compared the region-wise patterns of association with social isolation and loneliness using spatial map correlations, within and across cohorts. Third, we examined whether social isolation and loneliness, independently or jointly, are associated with brain aging. We estimated the brain age delta, defined as the gap between brain-predicted age and chronological age, using XGBoost (a gradient boosting method) and examined whether the associations were reproduced when the brain-age model was trained in the other cohort.

## Methods

### Data sources and participants

We analyzed T1-weighted MRI data from two cohorts: the UK Biobank (UKB) and the Tohoku Medical Megabank (ToMMo).

The UKB is a population-based cohort that provides extensive behavioral and demographic assessments, medical and cognitive measures, and biological samples from over 500,000 individuals in the United Kingdom (https://www.ukbiobank.ac.uk/). The analysis included T1-weighted images from the initial scans, focusing on data from over 60,000 individuals who passed the UKB quality checks. The subjects were aged 40–69 years, and those with missing evaluations of social isolation and loneliness, diseases or medical histories that could affect brain volume, or missing individual brain volume data (for details, see Supplementary Figure 1) were excluded, resulting in a final sample of 33,878 individuals. The UKB data analyses were conducted under the UKB application number 129122.

ToMMo is also a population-based cohort, similar to the UKB, comprising over 150,000 individuals in Japan (https://www.megabank.tohoku.ac.jp/). The analysis included data from over 12,000 individuals with MRI information (cohort release number 2.1.3), in addition to cohort study data from the baseline period (cohort release numbers 2.3.4, 2.8.2, and 2.7.5). To match the age range of the UKB sample, we restricted our sample to participants aged 40–69 years. As in the UKB database, we applied the same exclusion criteria (for details, see Supplementary Figure 1), resulting in a final sample size of 6,587 individuals. The application number for the use of ToMMo data was 2023-0005, and this research was conducted with approval from the Ethics Review Committee of Tohoku University Graduate School (2023-0006).

T1-weighted images from both cohorts had been processed using FreeSurfer and parcellated with the Destrieux cortical atlas^30^ and the aseg subcortical atlas.^31^ The resulting segmentations underwent quality control.

### Definition of social isolation and loneliness

In the UKB database, social isolation was assessed based on the following three questions: whether the individual lived alone, had social contact less than once a month, or participated in social activities less than once a week. One point was assigned for a “yes” response to each question, and individuals with a total score of two or more were classified as socially isolated. Loneliness was defined as answering “yes” to the following question: “Do you often feel lonely?” These definitions of social isolation and loneliness have been widely used in previous research.^19,25,28,32^

In the ToMMo database, social isolation was assessed using the Lubben Social Network Scale -6 (LSNS-6). This scale consists of six items, with three items related to family networks and three items related to non-family networks. Respondents indicated the number of individuals in their networks using a 6-point scale (e.g., “How many relatives/friends do you see or hear from at least once a month? “0 = none to 5 = nine or more). A score below 12 was used to identify social isolation.^33^ Loneliness was defined as a response with a frequency of “somewhat often” (approximately 1–2 days per week) or more to the item “I feel lonely” from The Center for Epidemiologic Studies Depression Scale (CES-D), which is a 4-point scale measuring depression.^34^

### Gray matter structure analysis in relation to social isolation and loneliness

We extracted 165 regional gray matter volume measures from the two databases: 148 cortical regions from the Destrieux atlas and 17 subcortical regions, including the brainstem, from the aseg atlas. First, residuals for each cortical and subcortical region were calculated to obtain comparable cortical volumes. A regression model was created with the gray matter volume of each region as the dependent variable and the estimated total intracranial brain volume (eTIV) and scan site as explanatory variables. Residuals were obtained by subtracting the predicted gray matter volume from the actual volume of each region. Because the ToMMo database does not include scan-site information, residualization was performed using eTIV. Subsequently, standardization was applied to each brain region, allowing for comparable volume data across regions while accounting for individual differences in brain size.

The presence or absence of social isolation and loneliness was binarized using the aforementioned criteria. An Elastic Net logistic regression model was created using preprocessed gray matter volumes, sex (0: male, 1: female), and standardized age as explanatory variables to predict binarized social isolation and loneliness. Elastic net regression combines L1 regularization (lasso) and L2 regularization (ridge) and serves as a technique for variable selection. It efficiently selects variables in high-dimensional data and improves predictive accuracy and interpretability.^35^ We adopted an elastic net regression model to examine gray matter regions associated with social isolation and loneliness. The data were randomly split into training and test datasets in an 80:20 ratio. Because of the imbalance in the number of cases between those with and without social isolation, as well as between those with and without loneliness, we calculated weights and performed 10-fold cross-validation to train the model. The α and λ parameters were optimized using grid search. The significance of the selected feature weights cannot be determined in the Elastic Net regression model, and multicollinearity can cause features to be selected as a group.^35^ Therefore, we conducted a permutation test by permuting the response variable (binary data for social isolation and loneliness) 2,000 times to assess the significance of the selected variables. Specifically, after permuting the response variable, we fitted an Elastic Net regression and recorded the feature weights of each explanatory variable in each iteration. We set a significance level of 5% and applied false discovery rate (FDR) correction for multiple comparisons. Finally, we conducted a logistic regression analysis on the test data for variables that were significant in the permutation test to calculate odds ratios.

### Within- and cross-cohort discrimination of social isolation and loneliness

We assessed whether gray matter structure (165 regions) could discriminate social isolation or loneliness at the individual level, using the area under the ROC curve (AUC) of Elastic Net logistic regression. To isolate the contribution of brain structure from demographic confounds, we used model A, a logistic regression with age and sex as the only predictors, and model B, an Elastic Net using brain features residualized for age, sex, and site. Residualization coefficients were estimated on training data and applied to test data; in cross-dataset analyses, each cohort was residualized using its own covariates.

Three evaluations were performed. Within-construct performance used an 80:20 holdout within each cohort, stratified by the social isolation × loneliness cross-classification, training on the 80% partition and evaluating AUC on the held-out 20%. Cross-construct transfer trained a classifier on one construct (e.g., social isolation) and evaluated it on the other (loneliness), within each cohort and in both directions. Cross-dataset transfer applied a model trained in one cohort to the same label in the other cohort. 95% confidence intervals for AUC were estimated using the percentile bootstrap (5,000 resamples of the test set).

### Spatial correlation of effect map

We assessed whether the spatial patterns of association between brain structure and social isolation and loneliness were similar. For each of 165 gray matter regions, we regressed regional volume on social isolation, loneliness, and covariates (age and sex) in a single model, and used the t-value of the social isolation and loneliness coefficients as that region’s effect, reflecting its unique association after mutual adjustment. This yielded, for each construct, an effect map consisting of a region-wise vector of t-values (165 dimensions). The spatial similarity between the social isolation and loneliness maps was quantified as the Spearman rank correlation (ρ) of t-values across regions. In addition to the within-cohort social isolation–loneliness correlation, we computed correlations for the same construct across cohorts (e.g., social isolation in UK Biobank versus in ToMMo). Because social isolation and loneliness partially overlap, this collinearity alone could induce spurious brain map correlations. To account for this, we generated a null distribution by permuting the paired labels (1,000 iterations) to test if the observed correlation exceeded the level attributable to label overlap. Multiple comparisons were FDR-corrected.

Due to measurement error in effect maps, the observed correlation between two maps is constrained by an upper bound (the noise ceiling) determined by their reliability, even if the underlying patterns are identical.^36^ The reliability of each map was estimated as the split-half reliability: the reference group was randomly split into two halves, an effect map was computed in each, and their correlation was Spearman-Brown corrected (200 iterations). The ceiling for a pair of maps was computed as √(reliability₁ × reliability₂). The observed correlation was judged to reflect a divergence beyond measurement error—that is, evidence of dissociation—when it fell below the 5th percentile of the bootstrapped ceiling distribution. We also computed the 95% confidence interval of the ceiling distribution and evaluated the robustness of each verdict based on the relationship between the observed correlation and the lower bound of this interval. Maps whose point-estimate reliability was negative or near zero (ceiling confidence-interval upper bound below 0.10) were treated as noise, and the comparison was deemed undetermined.

### Brain age prediction from brain volume

A model was created to predict participants’ age based on their brain volume data. Since volume information from white matter and ventricles, in addition to gray matter, is useful for age prediction,^37–39^ we added 11 volumes of white matter and ventricular data from the ASEG atlas, yielding 176 brain volumes. Pre-processing followed the same procedures as the residualization and standardization methods described above.

Here, we used the XGBoost Python package (https://xgboost.readthedocs.io/en/), an open-source library that implements gradient boosting, a form of ensemble learning with accelerated performance, and integrates advanced regularization. Because of its high accuracy, fast processing speed, and regularization that reduces overfitting, it has been widely used in previous brain age prediction studies.^27,28,40^ Hyperparameters were selected by Bayesian optimization (HYPEROPT package: https://github.com/hyperopt/hyperopt)^41^ minimizing the mean squared error of cross-validation over the reference group (subjects who were neither socially isolated nor lonely); the following parameters were optimized: maximum depth, number of estimators, learning rate, alpha regularization, lambda regularization, subsample, gamma, and col-sample by tree. The selected hyperparameters were used for all subsequent model fitting.

Brain age for the (a) reference group (subjects who were neither socially isolated nor lonely) was obtained from the out-of-fold predictions of a 10-fold, 10-repeat stratified cross-validation, so that each individual was predicted only by models that did not include them; predictions were averaged across the ten repeats. Brain age for the exposure groups—(b) lonely, (c) socially isolated, and (d) both lonely and socially isolated—was predicted using a final model trained on the entire reference group. Data splits were stratified by age in 10-year intervals (40s, 50s, and 60s) to keep the age distributions comparable across folds. Because sex-related trajectories have been reported in normal brain aging,³⁹⁻⁴² models were trained separately for each sex, and analyses of the full dataset used the brain-age delta computed separately for males and females.

### Estimating brain aging acceleration

We calculated the brain-age delta by subtracting chronological age from predicted brain age. To assess the predictive performance, we computed the root mean square error (RMSE) and mean absolute error (MAE) between predicted and chronological age, together with their Pearson correlation. For the reference group, these were evaluated on the out-of-fold predictions of the 10-fold, 10-repeat cross-validation and averaged across the ten repeats.^27^

Previous studies have shown a proportional bias in brain-age estimation.^42–45^ Therefore, we applied the established brain age bias correction method to our data. A linear regression between chronological age (Ω) and predicted brain age (Y) was estimated on the reference group’s out-of-fold predictions: Y = α * Ω + β. Using the resulting slope (α) and intercept (β), the correction was applied as follows: Corrected Predicted Brain Age = Predicted Brain Age + [Ω – (α * Ω + β)]. A single set of coefficients (α, β), estimated once on the reference group, was applied identically to the reference and all exposure groups, rather than being re-estimated per split; this yields a common correction across groups and avoids leakage of exposure-group information. The brain-age delta was defined as the corrected predicted brain age minus chronological age. After correction, the delta was essentially uncorrelated with chronological age (r ≈ 0), confirming that the proportional bias had been removed.

RMSE and MAE were computed both before and after correction. Because linear bias correction absorbs the age-dependent component of the error and can therefore make the corrected error appear artificially low, we report the uncorrected MAE as the primary index of predictive accuracy.

### Cross-cohort reproducibility

To test whether the associations of social isolation and loneliness with the brain-age delta were specific to the cohort in which the model was trained, we applied the model trained on the ToMMo reference group to UK Biobank participants, and vice versa, following the same procedure as the main analysis. In the target cohort, the delta was regressed on social isolation and loneliness with age and sex as covariates (bootstrap 95% CIs, 5,000 iterations).

### Smoking, living alone, and brain age delta

To interpret the results on social isolation and loneliness in relation to brain-age delta and confirm that our analysis pipeline functioned correctly, we examined two additional exposures: smoking and living alone. Smoking served as a positive control, being an established correlate of brain structure expected to yield a detectable effect if the pipeline functions correctly. Living alone was examined because, beyond providing external validation, it can be recorded simply and objectively, is captured in the complete enumeration of many national surveys and censuses,^46,47^ and is reflected in social policy. It therefore constitutes a practically important marker of social circumstances in its own right.

For each exposure, we computed the brain-age delta using the same procedure as in the main analysis, except that we redefined the reference group accordingly: subjects with no smoking history for the smoking analysis, and cohabiting subjects for the living-alone analysis. As before, we obtained the reference group’s brain age from out-of-fold cross-validation predictions and the exposure groups from a final model trained on the whole reference group; bias correction, sex-separate modeling, and all other steps were identical. Because the reference group differs across analyses, the training data differed accordingly.

Participants were divided into three groups: nonsmokers, former smokers, and current smokers. In the UKB dataset, we used the smoking status item (20116 0: never, 1: previous, 2: current) to classify participants’ smoking status.^48^ Respondents who answered “Prefer not to say (-3)” were excluded. In the ToMMo dataset, we used two items: “Do you have a lifetime cumulative number of cigarettes smoked exceeding 100?” (406250; 1: Yes, 2: No) and “Are you currently smoking?” (406260; 1: Yes, 2: No). Nonsmokers were defined as those who smoked fewer than 100 cigarettes in their lifetime and were not currently smoking; former smokers as those who smoked 100 or more cigarettes in their lifetime but were not currently smoking; and current smokers as those who were currently smoking.

A similar examination was conducted on individuals living alone, using cohabiting individuals as the reference group. In both the UKB dataset (29162 0: only me) and ToMMo dataset (410540 1: only me), we determined whether individuals lived alone based on questions about the presence and number of cohabitants.

## Statistical analysis

We summarized demographic characteristics separately for each cohort. We compared age between participants with and without social isolation, and between those with and without loneliness, using independent-samples t-tests; categorical characteristics were compared using chi-square tests. For the brain-age delta, we used a general linear model with social isolation and loneliness as predictors and age and sex as covariates (delta ∼ social isolation + loneliness + age + sex). We additionally fitted a model including their interaction (delta ∼ social isolation × loneliness + age + sex). Ninety-five percent confidence intervals and p-values for all coefficients were obtained by bootstrap resampling of participants (5,000 iterations, percentile method). To test whether effects differed by sex, a separate model included the interactions of social isolation and loneliness with sex (delta ∼ social isolation × sex + loneliness × sex + age).

Statistical tests were conducted using SPSS (version 29.0; IBM Corp., Armonk, NY, USA) or R (version 4.3.0) with the significance level set at 5%.

## Results

### Cohort characteristics

A flowchart of the participant selection process is shown in Supplementary Figure 1.

In total, 33,878 UKB participants (mean age, 54.7 ± 7.2 years; 49.7% female) and 6,587 ToMMo participants (mean age, 57.3 ± 8.6 years; 63.4% female) were included in the analysis. In the UKB, 3,737 individuals (11.03%) were classified as isolated and 3,138 (9.26%) as lonely. In the ToMMo, 1,560 individuals (23.68%) were classified as isolated and 946 (14.36%) as lonely. The overlap between social isolation and loneliness was limited: 640 UKB participants (1.9%) and 344 ToMMo participants (5.22%) met the criteria for both (see Supplementary Table 1). Detailed demographic characteristics stratified by social isolation and loneliness are presented in Table 1.

**Table 1.** Characteristics of study population in the UKB and ToMMo. Two-sided *p*-values were calculated using the t-test for continuous variables and the chi-squared test for categorical variables. The table lists the proportions within each group (overall, not isolated, socially isolated, not lonely, and lonely).

| UKB | All | Social isolation |  |  | Loneliness |  |  |
|  |  | Not isolated | Socially isolated | *p* value | Not lonely | Lonely | *p* value |
| N = 33878 |  | 30,141 | 3,737 |  | 30,740 | 3,138 |  |
|---|---|---|---|---|---|---|---|
| Age | 54.7 (7.2) | 54.8 (7.2) | 54.3 (7.7) | <0.001 | 54.9 (7.3) | 54.0 (7.4) | <0.001 |
| Sex |  |  |  | <0.001 |  |  | <0.001 |
| Female | 16844<br>(49.7%) | 14827<br>(49.2%) | 2017<br>(54.0%) |  | 15594<br>(50.7%) | 1250<br>(39.8%) |  |
| Male | 17034<br>(50.3%) | 15314<br>(50.8%) | 1720<br>(46.0%) |  | 15146<br>(49.3%) | 1888<br>(60.2%) |  |
| Ethnicity |  |  |  | <0.001 |  |  | 0.005 |
| White | 32832<br>(96.9%) | 29267<br>(97.1%) | 3565<br>(95.4%) |  | 29825<br>(97.0%) | 3007<br>(95.8%) |  |
| Mixed | 152<br>(0.4%) | 132<br>(0.4%) | 20<br>(0.5%) |  | 133<br>(0.4%) | 19<br>(0.6%) |  |
| Asian | 330<br>(1.0%) | 266<br>(0.9%) | 64<br>(1.7%) |  | 287<br>(0.9%) | 43<br>(1.4%) |  |
| Black | 196<br>(0.6%) | 162<br>(0.5%) | 34<br>(0.9%) |  | 169<br>(0.5%) | 27<br>(0.9%) |  |
| Other | 368<br>(1.1%) | 314<br>(1.0%) | 54<br>(1.4%) |  | 326<br>(1.1%) | 42<br>(1.3%) |  |
| Education |  |  |  | 0.005 |  |  | 0.009 |
| College/university degree | 17070<br>(50.4%) | 15214<br>(50.5%) | 1856<br>(49.7%) |  | 15565<br>(50.6%) | 1505<br>(48.0%) |  |
| Education to age 18 years | 5429<br>(16.0%) | 4856<br>(16.1%) | 573<br>(15.3%) |  | 4931<br>(16.0%) | 498<br>(15.9%) |  |
| Education to age 16 years | 9513<br>(28.1%) | 8456<br>(28.1%) | 1057<br>(28.3%) |  | 8556<br>(27.8%) | 957<br>(30.5%) |  |
| No qualifications | 1866<br>(5.5%) | 1615<br>(5.4%) | 251<br>(6.7%) |  | 1688<br>(5.5%) | 178<br>(5.7%) |  |
| Current smoker |  |  |  | 0.005 |  |  | 0.009 |
| Yes | 929<br>(2.7%) | 769<br>(2.6%) | 160<br>(4.3%) |  | 810<br>(2.6%) | 119<br>(3.8%) |  |
| Former | 10902<br>(32.2%) | 9657<br>(32.0%) | 1245<br>(33.3%) |  | 9899 (32.2%) | 1003<br>(32.0%) |  |
| No | 21950 (64.8%) | 19632<br>(65.1%) | 2318<br>(62.0%) |  | 19945<br>(64.9%) | 2005<br>(63.9%) |  |
| Other | 97<br>(0.3%) | 83<br>(0.3%) | 14<br>(0.4%) |  | 85<br>(0.3%) | 12<br>(0.4%) |  |
| Alcohol intake |  |  |  | <0.001 |  |  | <0.001 |
| More than three times a week | 15782<br>(46.6%) | 14371<br>(47.7%) | 1411<br>(37.7%) |  | 14548<br>(47.3%) | 1234<br>(39.3%) |  |
| Less than twice a week | 18093<br>(53.4%) | 15768<br>(52.2%) | 2325<br>(62.2%) |  | 16189<br>(52.6%) | 1904<br>(60.7%) |  |
| Other | 3<br>(0.01%) | 2<br>(0.01%) | 1<br>(0.03%) |  | 3<br>(0.01%) | 0<br>(0.00%) |  |
| Sleep duration |  |  |  | <0.001 |  |  | <0.001 |
| Less than 7 hours | 6967<br>(20.6%) | 6063<br>(20.1%) | 904<br>(24.2%) |  | 6154<br>(20.0%) | 813<br>(25.9%) |  |
| More than 7 hours | 26867<br>(79.3%) | 24042<br>(79.8%) | 2825<br>(75.6%) |  | 24548<br>(79.9%) | 2319<br>(73.9%) |  |
| Others | 44<br>(0.1%) | 36<br>(0.1%) | 8<br>(0.2%) |  | 38<br>(0.1%) | 6<br>(0.2%) |  |
| Living alone |  |  |  | <0.001 |  |  | <0.001 |
| Cohabitant | 27607<br>(81.5%) | 25792<br>(85.6%) | 1815<br>(48.6%) |  | 25711<br>(83.6%) | 1896<br>(60.5%) |  |
| Living alone | 6259<br>(18.5%) | 4337<br>(14.4%) | 1922<br>(51.4%) |  | 5019<br>(16.4%) | 1240<br>(39.5%) |  |
| Other | 12<br>(0.0%) | 11<br>(0.0%) | 1<br>(0.0%) |  | 12<br>(0.0%) | 0<br>(0.0%) |  |
| ToMMo | All | Social isolation |  |  | Loneliness |  |  |
|  |  | Not isolated | Socially isolated | *P* value | Not lonely | Lonely | *P* value |
| N = 6,587 |  | 5,027 | 1,560 |  | 5,641 | 946 |  |
| Age | 57.3 (8.6) | 57.6 (8.6) | 56.4 (8.7) | <0.001 | 57.5 (8.7) | 56.3 (8.4) | <0.001 |
| Sex |  |  |  | <0.001 |  |  | <0.001 |
| Female | 4174<br>(63.4%) | 3339<br>(66.4%) | 835<br>(53.5%) |  | 3498<br>(62.0%) | 676<br>(71.5%) |  |
| Male | 2413<br>(36.6%) | 1688<br>(33.6%) | 725<br>(46.5%) |  | 2143<br>(38.0%) | 270<br>(28.5%) |  |
| Education |  |  |  | 0.002 |  |  | <0.001 |
| Education to age 18 years | 3394<br>(51.5%) | 2581<br>(51.3%) | 813<br>(52.1%) |  | 2903<br>(51.5%) | 491<br>(51.9%) |  |
| Vocational education | 1798<br>(27.3%) | 1422<br>(28.3%) | 376<br>(24.1%) |  | 1500<br>(26.6%) | 298<br>(31.5%) |  |
| College/ university degree | 1374<br>(20.9%) | 1009<br>(20.1%) | 365<br>(23.4%) |  | 1223<br>(21.7%) | 151<br>(16.0%) |  |
| No qualifications | 21 (0.3%) | 15 (0.3%) | 6 (0.4%) |  | 15 (0.3%) | 6 (0.6%) |  |
| Current smoker |  |  |  | <0.001 |  |  | 0.241 |
| Yes | 679<br>(10.3%) | 486<br>(9.7%) | 193<br>(12.4%) |  | 581<br>(10.3%) | 98<br>(10.4%) |  |
| Former | 1811<br>(27.5%) | 1318<br>(26.2%) | 493<br>(31.6%) |  | 1572<br>(27.9%) | 239<br>(25.3%) |  |
| No | 4097<br>(62.2%) | 3223<br>(64.1%) | 874<br>(56.0%) |  | 3488<br>(61.8%) | 609<br>(64.4%) |  |
| Alcohol intake |  |  |  | <0.001 |  |  | 0.914 |
| More than three times a week | 4063<br>(61.7%) | 3030<br>(60.3%) | 1033<br>(66.2%) |  | 3478<br>(61.7%) | 585<br>(61.8%) |  |
| Less than twice a week | 2524<br>(38.3%) | 1997<br>(39.7%) | 527<br>(33.8%) |  | 2163<br>(38.3%) | 361<br>(38.2%) |  |
| Sleep duration |  |  |  | 0.16 |  |  | 0.288 |
| Less than 7 hours | 6282<br>(95.4%) | 4781<br>(95.1%) | 1501<br>(96.2%) |  | 5371<br>(95.2%) | 911<br>(96.3%) |  |
| More than 7 hours | 302<br>(4.6%) | 244<br>(4.9%) | 58<br>(3.7%) |  | 267<br>(4.7%) | 35<br>(3.7%) |  |
| Other | 3<br>(0.0%) | 2<br>(0.0%) | 1<br>(0.1%) |  | 3<br>(0.1%) | 0<br>(0.00%) |  |
| Living alone |  |  |  | <0.001 |  |  | <0.001 |
| Cohabitant | 6142<br>(93.2%) | 4726<br>(94.0%) | 1417<br>(90.8%) |  | 5356<br>(94.9%) | 786<br>(83.1%) |  |
| Living alone | 368<br>(5.6%) | 251<br>(5.0%) | 117<br>(7.5%) |  | 226<br>(4.0%) | 142<br>(15.1%) |  |
| Other | 78<br>(1.2%) | 52<br>(1.0%) | 26<br>(1.7%) |  | 61<br>(1.1%) | 17<br>(1.8%) |  |

### Gray matter volume associated with social isolation and loneliness

From the Elastic Net model, 57 regions associated with isolation and 16 regions associated with loneliness were selected from the UKB dataset, whereas 30 regions associated with isolation and 10 regions associated with loneliness were selected from the ToMMo dataset (Figure 2, Supplementary Table 2). After conducting 2,000 permutation tests, 32 regions associated with isolation and 16 regions associated with loneliness in the UKB were significant at the 5% level without correction, as were 14 regions associated with isolation and 10 regions associated with loneliness in the ToMMo dataset. After FDR correction, the significant regions that remained were 11 regions associated with isolation and all 16 regions associated with loneliness in the UKB. In the ToMMo dataset, seven regions were associated with isolation, and all 10 regions were associated with loneliness.

**Figure 1.**
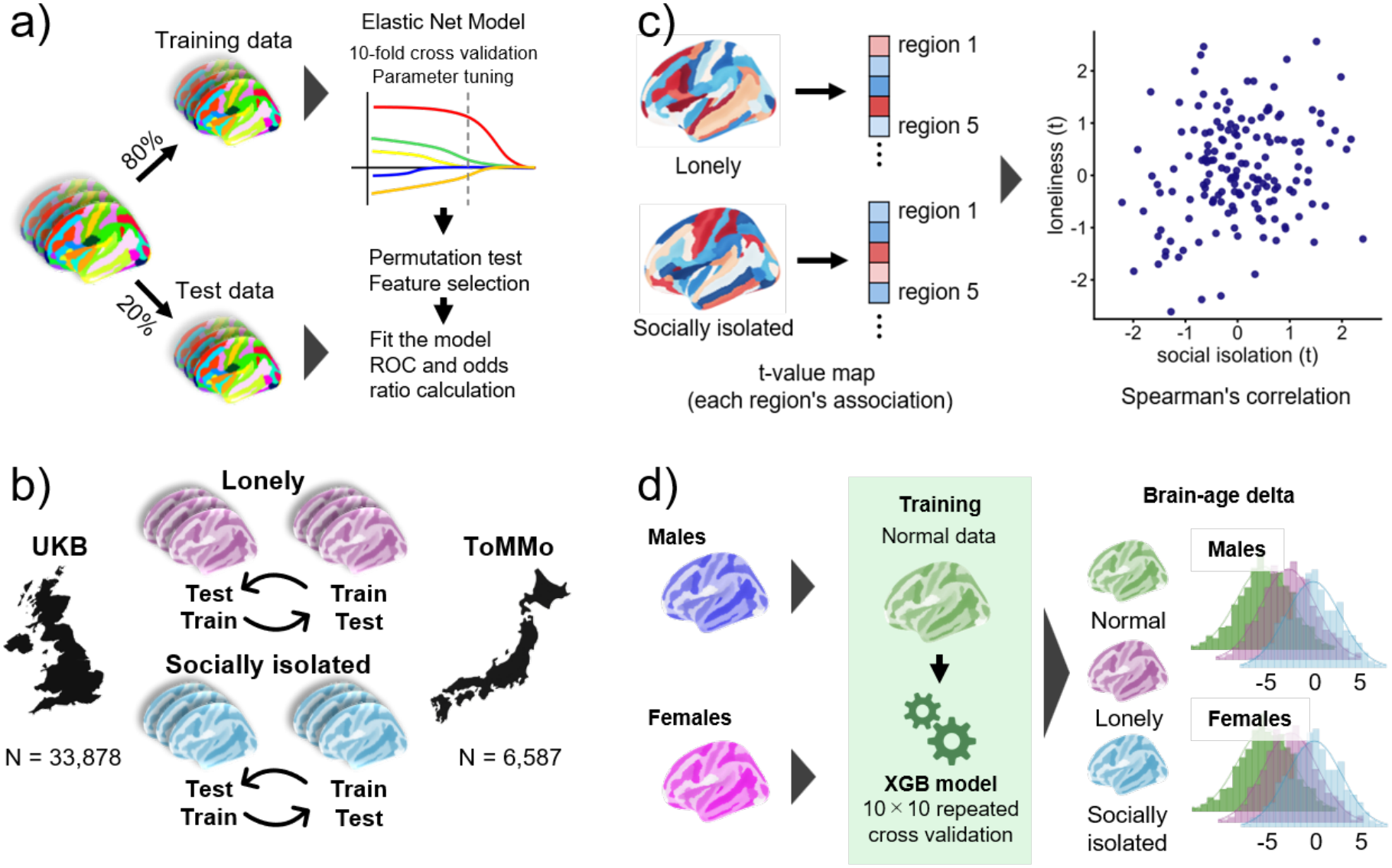
Overview of project analysis. This figure illustrates the main analyses of this project. (a) Gray matter regions associated with social isolation and loneliness were identified using Elastic Net logistic regression. Gray matter volumes were residualized against estimated total intracranial volume and scan site and standardized; within each cohort, an 80:20 split (stratified by the social isolation × loneliness cross-classification) was used, with 10-fold cross-validation and permutation testing on the training partition. Discrimination was evaluated on the held-out partition as the AUC, using brain features additionally residualized for age and sex to separate structural from demographic contributions. (b) Transfer was assessed in the same framework: a model trained in one cohort was applied to the other (cross-cohort), and a model trained on one construct was tested on the other within a cohort (cross-construct). (c) The effect maps of social isolation and loneliness—region-wise association t-values—were compared by their spatial correlation, benchmarked against a noise ceiling. (d) We examined the relationship between the brain-age delta and social isolation and loneliness. Separately by sex, an XGBoost model was trained on a reference group (neither isolated nor lonely) to predict age from brain structure. Brain age for the reference group was obtained from out-of-fold predictions from repeated cross-validation, and for isolated and lonely individuals from a final model trained on the full reference group.

**Figure 2.**
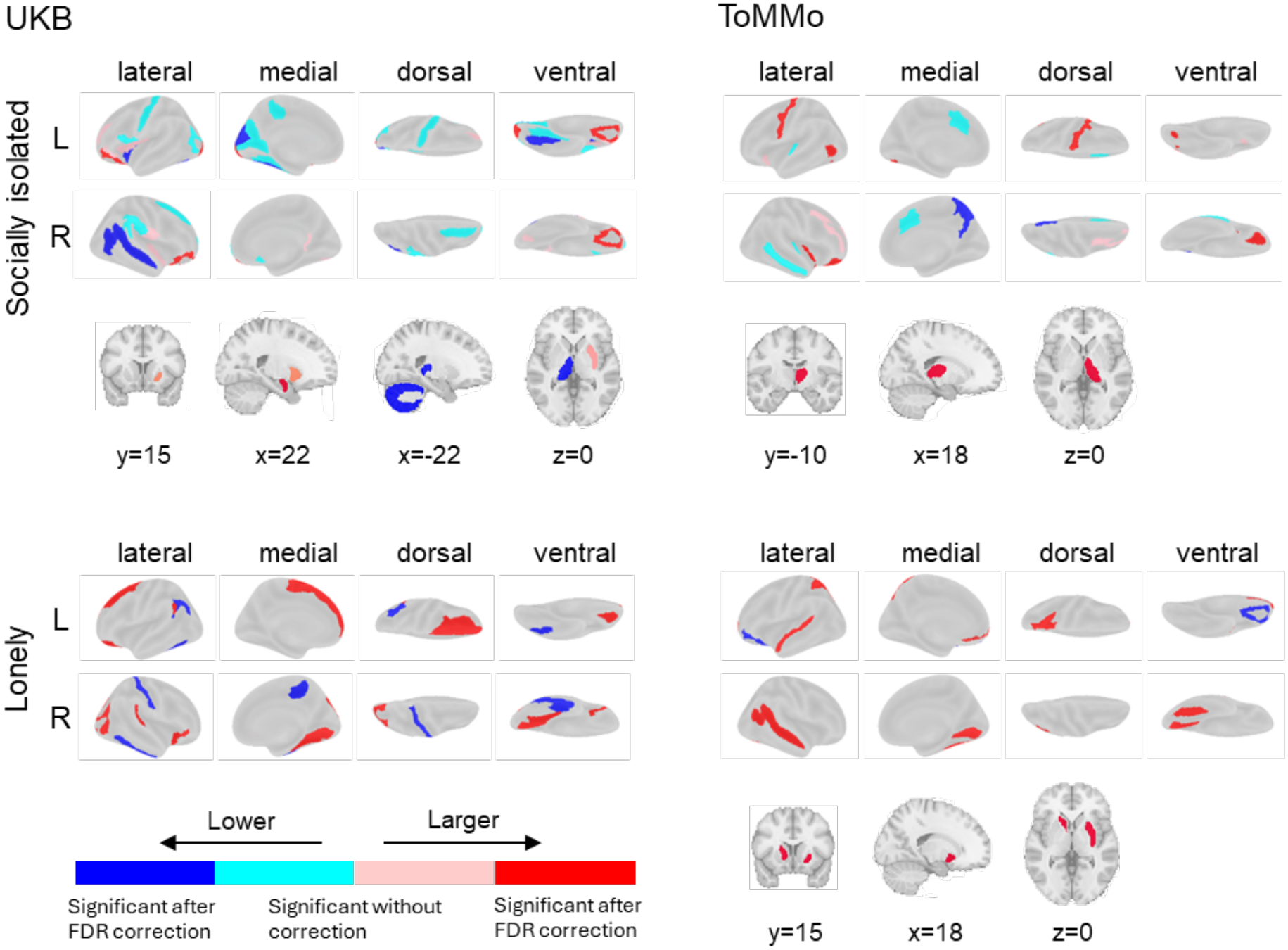
Brain structures associated with social isolation and loneliness in two databases. Permutation tests were conducted on the brain regions selected using the Elastic Net model to identify regions significant at the 5% level. Dark colors (blue and red) represent regions that remained significant after FDR correction, whereas light colors (light blue and pink) indicate regions that were significant without multiple comparison correction. Cool colors represent regions in which volume reduction is associated with isolation or loneliness, whereas warm colors represent regions in which volume increase is associated with isolation or loneliness. In the UKB dataset, no subcortical structure was associated with loneliness. UKB, UK Biobank; ToMMo, Tohoku Medical Megabank.

A map of the regions in which statistical significance was confirmed is shown in Figure 2. Regarding social isolation, the regions that remained statistically significant after FDR correction across both datasets included the thalamus, perisylvian insular region, orbital part of the frontal lobe, and anterior occipital sulcus. Similarly, for loneliness, the regions demonstrating significant effects were the lateral frontal lobe, orbital part of the frontal lobe, and superior temporal gyrus. Conversely, other regions exhibited distinct brain structural profiles when comparing social isolation and loneliness as well as across the two datasets. Logistic regression analysis was conducted using the selected brain regions in the test data, and odds ratios and 95% confidence intervals were calculated. Detailed results, including the beta values and *p*-values from the Elastic Net analysis, as well as coefficients, t-values, odds ratios, 95% confidence intervals, and *p-*values from the logistic regression analysis, are presented in Supplementary Table 2. Notably, the social isolation data are presented with and without FDR correction, considering the possibility of false negatives due to the large number of selected regions.

### Discrimination of social isolation and loneliness within and between datasets

Within each dataset, discrimination of social isolation and loneliness from brain structure was modest (Table 2). When brain features were residualized for age and sex (model B), only social isolation in UKB exceeded chance (AUC = 0.536, 95%CI [0.514, 0.558]); loneliness in UKB and both constructs in ToMMo were at chance. By contrast, a model using age and sex alone (model A) discriminated both constructs above chance in most conditions (AUC up to 0.600), indicating that much of the apparent discrimination reflects demographic rather than structural information. To examine whether social isolation and loneliness share structural correlates, we applied a model trained on one construct to the other within each cohort (cross-construct transfer). After residualizing age and sex (model B), transfer was at chance in all conditions (AUC = 0.500–0.518). Across datasets (cross-cohort transfer, model B), discrimination did not generalize for either construct (social isolation, AUC = 0.500– 0.507; loneliness, 0.501–0.506), indicating that the structural correlates do not transfer between cohorts.

**Table 2.**
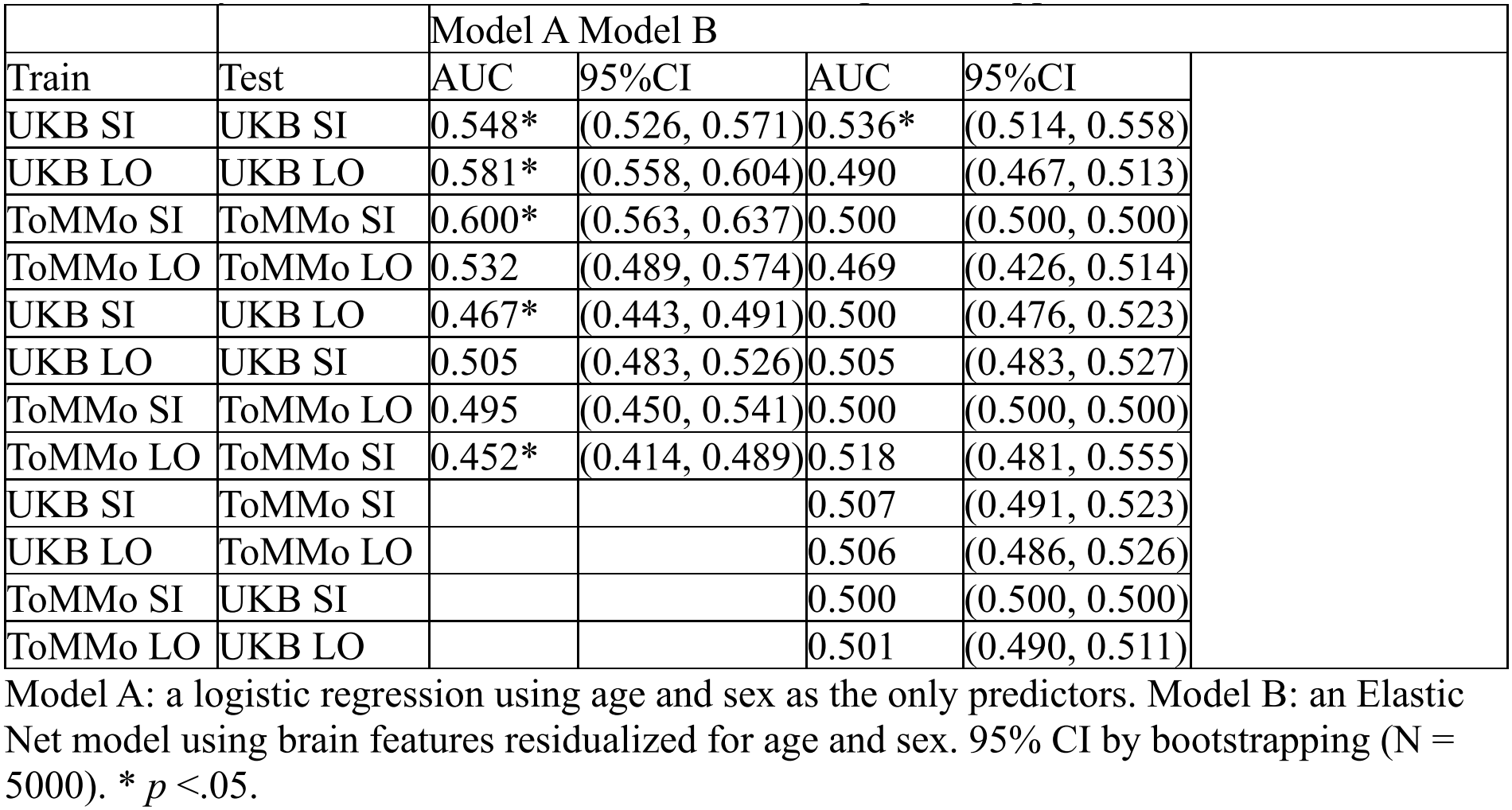
Discrimination performance (AUC) within and between databases. For the within-database analysis, a holdout method with a 20% test split was applied.

|  |  | Model A Model B |  |  |  |
| Train | Test | AUC | 95%CI | AUC | 95%CI |
|---|---|---|---|---|---|
| UKB SI | UKB SI | 0.548* | (0.526, 0.571) | 0.536* | (0.514, 0.558) |
| UKB LO | UKB LO | 0.581* | (0.558, 0.604) | 0.490 | (0.467, 0.513) |
| ToMMo SI | ToMMo SI | 0.600* | (0.563, 0.637) | 0.500 | (0.500, 0.500) |
| ToMMo LO | ToMMo LO | 0.532 | (0.489, 0.574) | 0.469 | (0.426, 0.514) |
| UKB SI | UKB LO | 0.467* | (0.443, 0.491) | 0.500 | (0.476, 0.523) |
| UKB LO | UKB SI | 0.505 | (0.483, 0.526) | 0.505 | (0.483, 0.527) |
| ToMMo SI | ToMMo LO | 0.495 | (0.450, 0.541) | 0.500 | (0.500, 0.500) |
| ToMMo LO | ToMMo SI | 0.452* | (0.414, 0.489) | 0.518 | (0.481, 0.555) |
| UKB SI | ToMMo SI |  |  | 0.507 | (0.491, 0.523) |
| UKB LO | ToMMo LO |  |  | 0.506 | (0.486, 0.526) |
| ToMMo SI | UKB SI |  |  | 0.500 | (0.500, 0.500) |
| ToMMo LO | UKB LO |  |  | 0.501 | (0.490, 0.511) |

Model A: a logistic regression using age and sex as the only predictors. Model B: an Elastic Net model using brain features residualized for age and sex. 95% CI by bootstrapping (N = 5000). \* *p* <.05.

To assess the similarity of the two constructs’ structural correlates more directly, we compared their effect maps—the region-wise association t-values—by spatial correlation (Table 3). In the unique model, the social isolation and loneliness maps in UKB correlated weakly (Spearman ρ = 0.123), exceeding the label-overlap permutation null (p = 0.044) but not surviving correction across the six comparisons (FDR q = 0.264); all other comparisons, including all cross-dataset ones, were non-significant. Relative to the noise ceiling (Table 3), the UKB social isolation–loneliness correlation fell below the ceiling (observed 0.123 vs ceiling 0.360), as did the cross-dataset social isolation correlation (0.076 vs 0.336); comparisons involving ToMMo loneliness were undetermined because that map’s reliability was indistinguishable from zero. However, the ceiling confidence intervals were wide, and their lower bounds approached the observed correlations, so these verdicts are suggestive rather than definitive.

**Table 3.** Spatial correlation of effect maps and observed correlation vs noise ceiling.

| Comparison | Spearman ρ | Null median | *p* (perm) | FDR *q* |
|---|---|---|---|---|
| SI_UKB vs LO_UKB | 0.123 | −0.093 | 0.044* | 0.264 |
| SI_UKB vs SI_ToMMo | 0.076 | −0.004 | 0.452 | 0.542 |
| SI_UKB vs LO_ToMMo | −0.103 | −0.000 | 0.330 | 0.542 |
| LO_UKB vs SI_ToMMo | 0.084 | 0.001 | 0.382 | 0.542 |
| LO_UKB vs LO_ToMMo | 0.111 | −0.002 | 0.272 | 0.542 |
| SI_ToMMo vs LO_ToMMo | −0.118 | −0.123 | 0.975 | 0.975 |
| Comparison | Obs. ρ | Ceiling | 95% CI | Result (one-sided) |
| SI_UKB vs LO_UKB | 0.123 | 0.360 | (0.130, 0.494) | below ceiling * |
| SI_UKB vs SI_ToMMo | 0.076 | 0.336 | (0.062, 0.461) | below ceiling * |
| SI_ToMMo vs LO_ToMMo | −0.118 | ≈ 0 | (0.000, 0.068) | undetermined |
| LO_UKB vs LO_ToMMo | 0.111 | ≈ 0 | (0.000, 0.094) | undetermined |

\* *p* <.05

### Social isolation, loneliness, and brain aging

We trained an XGBoost model to estimate age from brain structure in a reference group (individuals who were neither isolated nor lonely) and computed the brain-age delta as the difference between estimated and chronological age.

In UKB, the brain-age delta showed a consistent ordering across groups: individuals with loneliness only (mean +0.118, SE 0.070), social isolation only (+0.165, SE 0.065), and both (+0.307, SE 0.147) all exceeded the reference group (Figure 3). A general linear model confirmed a significant effect of social isolation (β = 0.169, 95% CI [0.049, 0.294], *p* = 0.006), whereas loneliness was not significant (β = 0.123, 95% CI [−0.006, 0.255], *p* = 0.063). The interaction between social isolation and loneliness was not significant (β = 0.021, 95% CI [−0.322, 0.360], p = 0.910), and the combined group was well approximated by the sum of the two main effects, indicating that the two exposures were independently associated with the delta. Effects did not differ by sex (social isolation × sex, *p* = 0.665; loneliness × sex, *p* = 0.818). In ToMMo, none of these effects were significant (social isolation β = -0.033, 95% CI [-0.277, 0.219], *p* = 0.786; loneliness β = 0.011, 95% CI [-0.299, 0.315], *p* = 0.939; interaction β = -0.207, 95% CI [-0.865, 0.439], p = 0.509). The power to detect an interaction was limited by the small number of individuals with both exposures (UK Biobank n = 640, ToMMo n = 344). Results were unchanged when using the uncorrected delta. In both cohorts, the between-repeat standard deviation of individual deltas (0.566 years in UK Biobank, 0.768 in ToMMo) and the MAE (4.19–4.56 years) far exceeded the group-level differences, indicating that these associations are detectable only at the group level, not for individual prediction.

**Figure 3.**
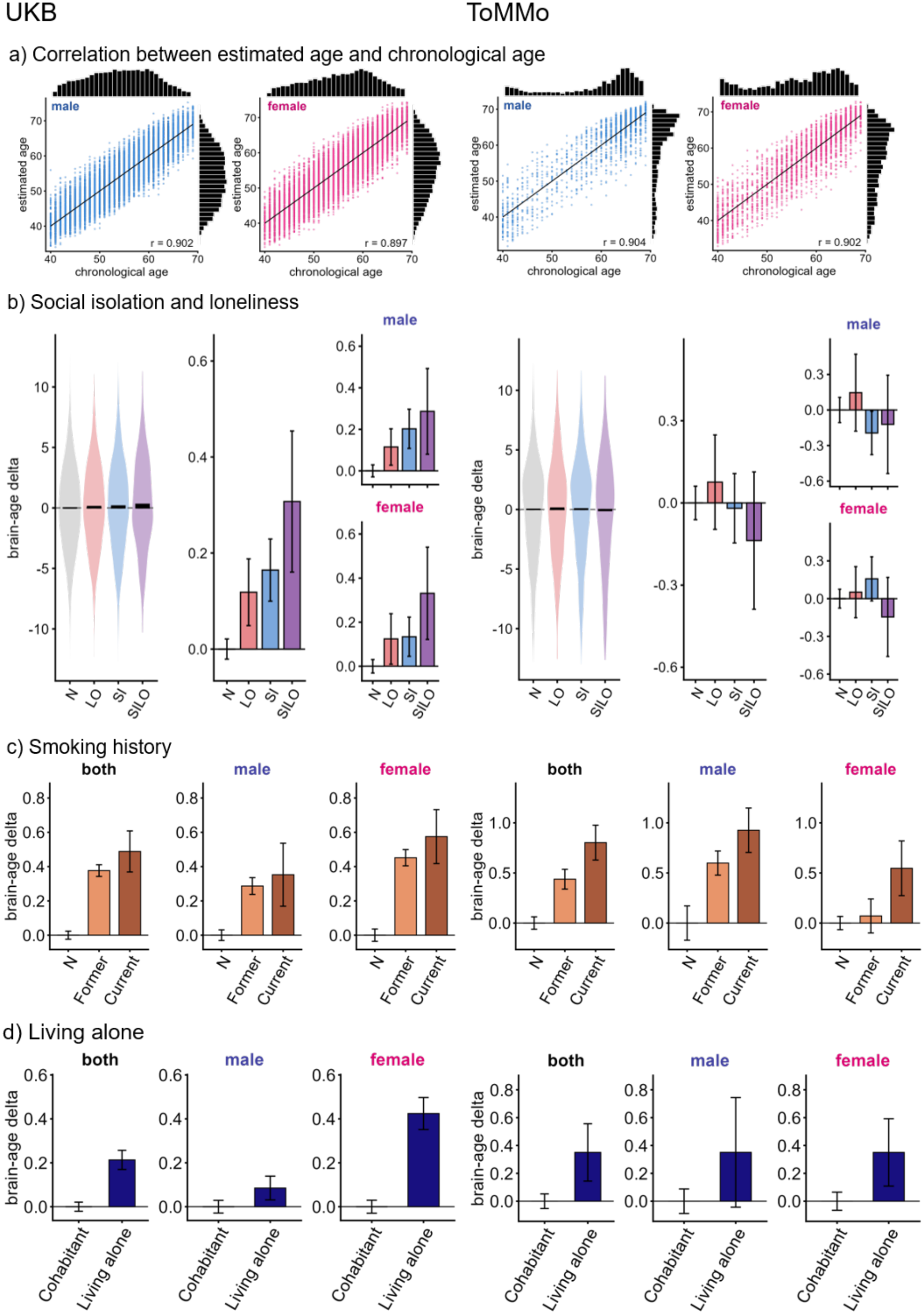
Social isolation, loneliness, smoking history, living alone and brain-age delta. The left panel shows results from the UKB, whereas the right panel shows results from the ToMMo. The top panel shows the correlation between the estimated age and chronological age based on brain structures in subjects who were neither lonely nor isolated. This indicates the accuracy of the sex-separated models, all of which demonstrated a high correlation coefficient (r = 0.897–0.904). The black line represents the line where the estimated age matches the chronological age (a). The black bar within the violin plot represents the mean value for each group, which corresponds to the enlarged bar graph immediately on the right. It shows the overall data and the data according to sex. Error bars indicate standard error. Brain-age delta related to social isolation and loneliness (b), smoking history (c), and living alone (d). The left panel presents combined data for both sexes, whereas the right panel shows data separated by sex. SI, social isolation; LO, loneliness; SILO, social isolation and loneliness; N, reference group (defined per analysis: neither isolated nor lonely for b, nonsmokers for c, and cohabiting individuals for d).

The cross-cohort analysis of the brain-age delta—that is, applying the model trained on ToMMo to UK Biobank participants—reproduced the association between social isolation and a higher brain-age delta (β = 0.214, 95% CI [0.075, 0.354], p = 0.003), whereas loneliness showed no association (β = 0.009, 95% CI [−0.142, 0.160], p = 0.904). Because this model was trained on an independent cohort, the social isolation effect is unlikely to reflect a property of the UK Biobank model and instead appears intrinsic to the brain structural data. In the reverse direction (the UK Biobank model applied to ToMMo), neither social isolation (β = 0.057, 95% CI [−0.143, 0.256], p = 0.578) nor loneliness (β = 0.148, 95% CI [−0.093, 0.388], p = 0.229) showed an effect, consistent with the absence of a detectable social isolation effect in ToMMo.

As a positive control, smoking was associated with a higher brain-age delta in both datasets. In UK Biobank, both former smoking (β = 0.374 [0.292, 0.456], p < 0.001) and current smoking (β = 0.483 [0.237, 0.722], *p* < 0.001) were significant; the same held in ToMMo (former, β = 0.315 [0.051, 0.579], *p* = 0.020; current, β = 0.688 [0.318, 1.073], p < 0.001). These effects were comparable to or larger than those of social isolation, confirming that the pipeline detects an established structural effect. Living alone was also associated with a higher delta in UK Biobank (β = 0.227 [0.131, 0.324], p < 0.001), whereas in ToMMo the effect was in the same direction but not significant (β = 0.348 [−0.088, 0.784], p = 0.118).

To confirm that the brain-age delta reflects age-related change, we examined its association with cognitive performance. The corrected delta showed a weak negative correlation with cognitive ability in both datasets (UKB: r = −0.077, p < 0.001; ToMMo: r = −0.095, p < 0.001), consistent with an older-appearing brain being associated with lower cognitive performance. The associations of social isolation, loneliness, and their interaction with cognitive performance are shown in Supplementary Figure 3.

The XGBoost hyperparameters and estimation accuracy (MAE and RMSE, before and after correction) are shown in Supplementary Tables 3 and 4.

## Discussion

This is, to our knowledge, the first study to investigate and compare the neurostructural signatures of social isolation and loneliness using two large datasets (UKB and ToMMo) from different cultural contexts. Across our three independent analyses—Elastic Net discrimination, region-wise effect maps, and brain-age estimation—social isolation and loneliness showed an asymmetric relationship with brain structure. Social isolation was associated with weak but consistent structural signatures, whereas loneliness showed no clear association. These effects were nonetheless small, detectable only at the group level, and their cross-cultural interpretation remains constrained by the limited availability of large non-Western neuroimaging cohorts.

In the investigation of gray matter regions associated with social isolation and loneliness, more areas were related to social isolation than to loneliness before FDR correction in both databases. Regions related to social isolation included the amygdala, thalamus, insula, inferior parietal lobule, orbitofrontal cortex, and middle temporal gyrus, consistent with previous studies.^18,20,21,49–52^ Similarly, regions associated with loneliness included the lateral prefrontal cortex, orbitofrontal region of the frontal lobe, inferior parietal lobule, middle temporal gyrus, superior temporal gyrus, caudate, putamen, and fusiform gyrus, consistent with previous studies.^8,18,19,22,25,50^ These results indicate that, in both cohorts, social isolation and loneliness are associated with group-level differences in brain structure. Regions associated with social isolation were selected approximately twice as often as those associated with loneliness; this trend was consistent across both databases. This is similar to reports examining plasma proteomic signatures related to social isolation and loneliness.^25^ In their study, the number of proteins associated with social isolation was six times greater than the number associated with loneliness, with 85% of the proteins overlapping between social isolation and loneliness.^25^ This asymmetry—stronger and more consistent correlates for social isolation—was consistent across our subsequent analyses.

We next examined whether brain structure alone could identify isolated or lonely individuals, that is, whether the group-level associations translate into individual-level discrimination. Discrimination from gray matter volume features alone was weak: only social isolation in UK Biobank exceeded chance (AUC = 0.536, 95% CI [0.514, 0.558]), whereas loneliness in UK Biobank and both constructs in ToMMo did not. The reliable group-level correlates but weak individual-level discrimination suggest that the small mean differences do not provide enough information to distinguish individuals, consistent with the small effect sizes typical of brain-wide association studies.^53^

To test more directly whether social isolation and loneliness are associated with distinct structural patterns, we compared their region-wise effect maps against a noise ceiling (Table 3).^36^ In the unique model, the correlation between the social isolation and loneliness maps in UK Biobank (ρ = 0.123) fell below this ceiling (0.360), suggesting that their structural correlates are not fully overlapping. However, the lower bounds of the ceiling confidence intervals lay close to the observed correlations, so this evidence is limited. We therefore interpret these maps as partially, rather than wholly, distinct.

A more consistent pattern was the lack of cross-cohort generalization. The same-construct map correlations across cohorts were non-significant (e.g., social isolation in UK Biobank vs ToMMo, ρ = 0.076), and a classifier trained to discriminate either construct in one cohort did not transfer to the other (cross-cohort AUCs 0.500–0.507). Where structural correlates were present, they did not generalize between the two cohorts. Thus, the spatial organization of these correlates could not be confidently resolved, reflecting the low reliability of the effect maps at these effect sizes. The loneliness maps in particular carried little reliable signal, so that the weak map correlations cannot distinguish whether the two constructs have genuinely distinct substrates or whether loneliness simply lacks a detectable correlate.

To further investigate the associations of social isolation and loneliness with brain aging, we calculated the brain-age delta—the difference between brain-predicted and chronological age—for the loneliness-only, social-isolation-only, and co-occurring groups. A growing body of biological evidence links social disadvantages, including social isolation and loneliness, to aging.^24,25^ Given that the brain age delta has been associated with age-related diseases such as mild cognitive impairment and Alzheimer’s disease,^27,54,55^ it is pertinent to examine these effects. The performance of age prediction from brain structures using XGBoost was confirmed to be comparable to that reported in similar prior studies, with an MAE of 2.96–3.16 and an RMSE of 3.67–3.96 after linear bias correction in the UKB cohort^26–28^ (Supplementary Table 4).

In the UKB dataset, the mean brain-age delta increased across the exposed groups in the following order: loneliness only < social isolation only < both social isolation and loneliness. However, only social isolation was statistically significant. In addition, a model trained entirely on the ToMMo cohort reproduced the association between social isolation and a higher brain-age delta when applied to the UKB cohort (β = 0.214, p = 0.003), arguing against an artifact of the UKB-derived model. Conversely, loneliness showed no significant effect across analyses. This suggests that the association was not specific to the model trained on the UKB cohort.

Given ToMMo’s smaller sample size and lower proportion of male participants, we examined smoking and living alone as additional exposures to assess whether the analysis pipeline could detect established associations in both cohorts. Previous studies have shown that smoking is associated with a higher brain-age delta in the UKB dataset,^56–58^ and the impact of living alone on brain structure has also been suggested.^59,60^ Smoking, an established correlate of the brain-age delta, was associated with a higher delta in both datasets, confirming pipeline sensitivity. Living alone was associated with a higher delta in UK Biobank but not in ToMMo, where the smaller and sex-imbalanced sample limited power.

Considering this result, the weak or absent associations for social isolation or loneliness are unlikely to reflect insufficient sensitivity. This is especially clear for loneliness, which was not detected even where smoking was, and more plausibly indicates that its effect on brain structure is smaller.

Taken together, our three analyses converged on a consistent asymmetry. Across spatial correlations of regional effect maps, individual-level discrimination, and brain-age estimation, social isolation showed a weak but reproducible structural signal most clearly in UK Biobank and robust to the choice of training cohort, whereas loneliness showed little or no reliable association in any analysis. This asymmetry may not be specific to brain structure. In the same UKB cohort, plasma proteomic analyses found that social isolation was associated with roughly six times as many proteins as loneliness, with isolation-specific enrichment in inflammatory and signaling pathways.^25^ The convergence of our structural findings with this proteomic asymmetry suggests that social isolation is more broadly and consistently linked to biological markers than loneliness.

Two non-exclusive interpretations may account for the weaker signal for loneliness. First, loneliness may truly have weaker structural correlates; as a subjective appraisal of relationship quality, it may be less tightly coupled to specific brain structure than the objective, behaviorally grounded measure of social isolation. Second, loneliness may have more heterogeneous correlates. Social isolation and loneliness are partially distinct constructs shaped by various contexts and psychological states: multiple types of social isolation have been described, based on their causes, coping strategies, and tendencies toward social participation,^61^ and the experience of loneliness likewise varies, acting adaptively as a warning signal for social engagement or becoming chronic and leading to problems in social behavior.^62^ If such heterogeneous situations and psychological states, sustained over different durations, map onto diverse structural differences, they will be harder to detect. These interpretations point to directions for future studies. If loneliness has intrinsically weak structural correlates, its associations should remain weak even with improved measurement. If, instead, its correlates are heterogeneous, it may be possible to separate chronic from transient loneliness through longitudinal data collection, experience sampling methods, or sensing data.

Our analyses also provide a quantitative benchmark for the magnitude of these associations. In a sample of nearly 34,000, the structural correlates of social isolation and loneliness were consistently small. The large sample allowed us to estimate these small associations more precisely than smaller studies can, providing a useful benchmark for future research. This is consistent with recent evidence that brain-wide structural associations with psychological traits are small and need very large samples to estimate reliably.^53^ Knowing how small these effects are helps future studies plan for adequate power and sets realistic expectations for what structural MRI can reveal about social experience.

Between-cohort differences should be interpreted cautiously because they cannot be attributed to culture: the cohorts differed in measurement instruments, scanner and acquisition protocols, and sample size. Moreover, given the small effect sizes, the null findings in ToMMo are more consistent with limited statistical power than with a true absence of effect. Qualitative cross-cultural work suggests that, although the core definitions and causes of loneliness may differ little across cultures, its expression and context are culture-specific and may call for different intervention strategies.^12,13^ Addressing such questions, however, remains constrained by currently available resources. Influential findings in this field have been drawn largely from Western cohorts.^11^ Although ToMMo is among the largest non-Western neuroimaging cohorts, even at a sample size exceeding 6,000, it remains far smaller than UK Biobank. Establishing whether the structural correlates of social isolation and loneliness genuinely differ across cultures will therefore require developing large-scale non-Western neuroimaging resources.

Several limitations should be noted. We examined predictive performance to assess whether the structural correlates of social isolation and loneliness are separable at the group level, and we do not propose these structural measures as biomarkers of either condition. There are no clearly defined cut-off scores for social isolation or loneliness,^63–65^ and we grouped participants by the presence or absence of each based on operational definitions from previous research. In particular, the items used to assess loneliness differed between the two databases. In the UKB, loneliness was evaluated with a single question (“Do you feel lonely?”), whereas ToMMo defined loneliness from a single item of the CES-D. Although both approaches have been used in numerous prior studies and possess a certain degree of validity,^19,25,28,32^ differences in measurement items can influence the results. For example, the UCLA Loneliness Scale captures chronic loneliness, whereas the CES-D assesses situational loneliness over the preceding week,^66^ and the brain regions reported to be associated with loneliness may differ depending on which scale is used.^67^ Part of the difference we observed between cohorts may therefore reflect differences in measurement rather than in the underlying biology. More rigorous cross-cultural comparisons will require large, internationally harmonized cohorts using common measures and imaging protocols.

Across two cohorts and several complementary analyses, social isolation showed a weak brain-structural association in the UKB, whereas loneliness showed no clear association. The brain-age association with social isolation was reproduced when the model was trained in the other cohort, suggesting that it was not specific to the UKB-trained model. These effects were nonetheless small throughout: they were detectable at the group level but not sufficient to identify individuals. However, the association was not detected in the ToMMo sample itself, underscoring the limited cross-cohort evidence. Therefore, whether the structural correlates of social isolation and loneliness differ across cultures cannot be settled until non-Western neuroimaging resources reach a comparable scale. Building large, internationally harmonized cohorts in non-Western populations will be essential for establishing whether the neural correlates of social disconnection are shared across populations or shaped by culture.

## Data availability

The data used in this study are available from the UK Biobank (https://www.ukbiobank.ac.uk) and Tohoku Medical Megabank (https://www.megabank.tohoku.ac.jp/), subject to restrictions. These data are not publicly available and are based on licensing agreements. The data used in this study were accessed using the following application numbers (UKB: 129122, ToMMo: 2023-0005).

## Code availability

Custom scripts for the analyses are made available via the following GitHub repository: https://anonymous.4open.science/r/UKB-ToMMo-cohort-project-2478/

## Acknowledgments

This study was supported by JST RISTEX, Japan (grant number JPMJRS22K3).

## Contributions

KY, RA, and AI conceived and designed this study. KY performed the data analysis and visualization with the support of RA and AI. All authors contributed to interpreting the results and revising the manuscript. KY drafted the paper. KY and AI had full access to the data, and SM provided access to ToMMo. All the authors have read and approved the final manuscript.

## Additional information

Supplementary material available at **

