## Supplementary for "Brain Structural Correlates of Social Isolation and Loneliness: A Dual-Cohort Study of 40,000 Individuals in the UK and Japan"

***
Supplementary information
***

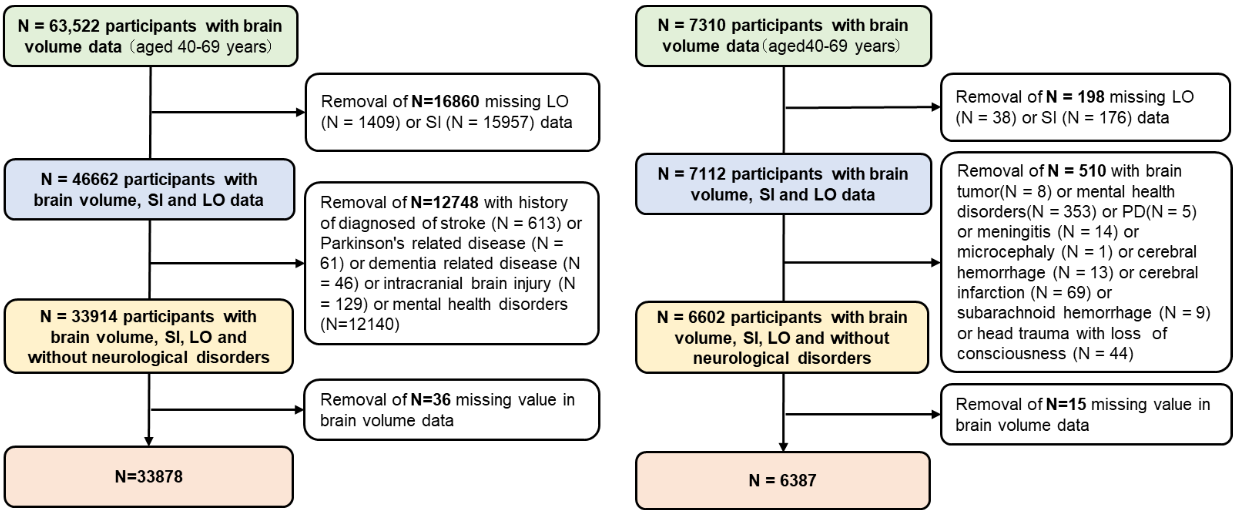


**Supplementary Figure 1.** Participant selection flow.
Participants aged 40 to 69 with missing loneliness (LO) and social isolation (SI) data were excluded. Subsequently, individuals with conditions that could affect brain volume (e.g., brain injury, neurodegenerative diseases, or mental disorders) were also excluded. Finally, participants with missing brain volume data were excluded, resulting in 33,878 and 6, 587 subjects in the UKB and ToMMo datasets, respectively. PD: Parkinson’s Disease

**Supplementary Table 1**

A check of the overlap between loneliness and isolation revealed no significant overlap.

| UKB | Lonely | Not lonely |
| --- | --- | --- |
| **Socially isolated** | 640 (1.90%) | 3097 (9.14%) |
| **Not socially isolated** | 2498 (7.37%) | 27643 (81.59%) |

| ToMMo | Lonely | Not lonely |
| --- | --- | --- |
| **Socially isolated** | 344 (5.22%) | 1216 (18.46%) |
| **Not socially isolated** | 602 (9.14%) | 4425 (67.18%) |

**Supplementary Table 2**

Variables were selected using Elastic Net analysis, and odds ratios (OR) and statistics were calculated using logistic regression analysis. This shows the cases where variables selected by FDR correction in the Elastic Net analysis were input into the logistic regression analysis, as well as the cases where variables selected at the 5% level (without FDR correction) were input into the logistic regression analysis. Regarding loneliness, all variables were deemed significant after FDR correction in both the UKB and ToMMo. However, regarding social isolation, some variables are significant at the 5% level without correction but are not considered significant after FDR correction.

FDR-corrected

| UKB Lonely FDR | Elastic net | | Logistic regression | | | | | |
| --- | --- | --- | --- | --- | --- | --- | --- | --- |
| variable name | weight | *p*-value | coefficient | t-value | OR | CI Lower | CI Upper | *p*-value |
| age | -0.084 | 0.000 | -0.093 | -1.990 | 0.912 | 0.832 | 0.999 | 0.047 |
| sex | -0.343 | 0.000 | -0.500 | -5.632 | 0.607 | 0.510 | 0.722 | 0.000 |
| R Inferior Frontal Gyrus (Orbital Part) | 0.010 | 0.003 | 0.003 | 0.060 | 1.003 | 0.917 | 1.097 | 0.952 |
| L Superior Frontal Gyrus | 0.012 | 0.002 | -0.016 | -0.308 | 0.984 | 0.887 | 1.091 | 0.758 |
| R Medial Occipitotemporal Lingual Gyrus | 0.012 | 0.000 | -0.003 | -0.055 | 0.997 | 0.913 | 1.090 | 0.956 |
| R Middle Occipital Gyrus | -0.004 | 0.003 | -0.060 | -1.218 | 0.942 | 0.856 | 1.037 | 0.223 |
| R Superior Occipital Gyrus | 0.009 | 0.002 | 0.050 | 1.064 | 1.051 | 0.959 | 1.153 | 0.287 |
| L Inferior Parietal Angular Gyrus | -0.018 | 0.001 | 0.036 | 0.747 | 1.036 | 0.944 | 1.138 | 0.455 |
| R Postcentral Gyrus | 0.002 | 0.004 | 0.062 | 1.356 | 1.064 | 0.973 | 1.164 | 0.175 |
| R Superior Temporal Gyrus (Temporoparietal Plane) | 0.008 | 0.003 | -0.030 | -0.663 | 0.971 | 0.889 | 1.060 | 0.507 |
| R Inferior Temporal Gyrus | -0.020 | 0.001 | -0.096 | -1.948 | 0.908 | 0.824 | 1.001 | 0.051 |
| R Cingulate Limbic Sulcus | -0.039 | 0.000 | -0.031 | -0.690 | 0.969 | 0.887 | 1.059 | 0.490 |
| R Anterior Circular Insular Sulcus | 0.003 | 0.003 | 0.002 | 0.043 | 1.002 | 0.916 | 1.097 | 0.965 |
| R Collateral Transverse Anterior Sulcus | -0.003 | 0.004 | -0.021 | -0.456 | 0.979 | 0.893 | 1.073 | 0.648 |
| L Superior Frontal Sulcus | 0.015 | 0.001 | 0.058 | 1.255 | 1.060 | 0.968 | 1.160 | 0.209 |
| L Lateral Occipitotemporal Sulcus | -0.018 | 0.000 | 0.011 | 0.236 | 1.011 | 0.926 | 1.104 | 0.814 |
| R Medial Occipitotemporal Sulcus and Lingual Sulcus | 0.015 | 0.003 | -0.001 | -0.031 | 0.999 | 0.910 | 1.096 | 0.975 |
| L H-shaped Orbital Sulcus | 0.003 | 0.004 | -0.003 | -0.064 | 0.997 | 0.910 | 1.092 | 0.949 |

| UKB Social isolation FDR | Elastic net | | Logistic regression | | | | | |
| --- | --- | --- | --- | --- | --- | --- | --- | --- |
| variable name | weight | *p*-value | coefficient | t-value | OR | CI Lower | CI Upper | *p*-value |
| age | -0.045 | 0.000 | -0.107 | -2.461 | 0.899 | 0.826 | 0.979 | 0.014 |
| sex | 0.138 | 0.000 | 0.236 | 2.930 | 1.266 | 1.081 | 1.482 | 0.003 |

| | | | | | | | | |
|---|---|---|---|---|---|---|---|---|
| R Amygdala | 0.033 | 0.001 | 0.070 | 1.626 | 1.073 | 0.986 | 1.167 | 0.104 |
| L Cerebellar Cortex | -0.030 | 0.003 | -0.111 | -2.717 | 0.895 | 0.826 | 0.970 | 0.007 |
| L Thalamus | -0.025 | 0.004 | 0.016 | 0.368 | 1.016 | 0.933 | 1.107 | 0.713 |
| L Cuneus | -0.021 | 0.006 | 0.061 | 1.358 | 1.063 | 0.973 | 1.162 | 0.175 |
| L Short Insular Gyrus | -0.031 | 0.004 | -0.048 | -1.119 | 0.953 | 0.877 | 1.037 | 0.263 |
| L Fusiform Gyrus | -0.021 | 0.011 | -0.028 | -0.679 | 0.972 | 0.895 | 1.055 | 0.497 |
| L Orbital Gyrus | 0.025 | 0.003 | -0.019 | -0.378 | 0.981 | 0.888 | 1.083 | 0.705 |
| R Orbital Gyrus | 0.033 | 0.000 | 0.090 | 1.838 | 1.095 | 0.994 | 1.205 | 0.066 |
| L Occipital Pole | 0.021 | 0.009 | -0.025 | -0.535 | 0.975 | 0.891 | 1.068 | 0.593 |
| R Anterior Occipital Sulcus | -0.026 | 0.005 | -0.031 | -0.763 | 0.969 | 0.895 | 1.050 | 0.445 |
| R Superior Temporal Sulcus | -0.033 | 0.001 | -0.082 | -1.948 | 0.921 | 0.848 | 1.001 | 0.051 |

| ToMMo Lonely FDR | Elastic net | | Logistic regression | | | | | |
|---|---|---|---|---|---|---|---|---|
| Valuable name | weight | *p*-value | coefficient | t-value | OR | CI Lower | CI Upper | *p*-value |
| sex | 0.334 | 0.000 | 0.430 | 2.437 | 1.537 | 1.087 | 2.171 | 0.015 |
| L Caudate | 0.021 | 0.005 | 0.051 | 0.564 | 1.052 | 0.881 | 1.257 | 0.573 |
| R Putamen | 0.025 | 0.005 | 0.020 | 0.213 | 1.020 | 0.852 | 1.221 | 0.831 |
| L Frontal Pole Gyrus and Sulcus | 0.040 | 0.002 | 0.019 | 0.234 | 1.019 | 0.868 | 1.197 | 0.815 |
| L Orbital Gyrus | -0.004 | 0.011 | 0.090 | 0.988 | 1.095 | 0.915 | 1.310 | 0.323 |
| L Superior Parietal Gyrus | 0.001 | 0.020 | 0.020 | 0.246 | 1.020 | 0.868 | 1.199 | 0.806 |
| L Superior Temporal Gyrus (Lateral Part) | 0.001 | 0.019 | 0.140 | 1.586 | 1.150 | 0.967 | 1.368 | 0.113 |
| L Orbital Sulcus | 0.001 | 0.033 | 0.025 | 0.322 | 1.026 | 0.879 | 1.196 | 0.748 |
| R Lateral Occipitotemporal Fusiform Gyrus | 0.003 | 0.017 | 0.031 | 0.363 | 1.031 | 0.873 | 1.218 | 0.717 |
| R Medial Occipitotemporal Lingual Gyrus | 0.010 | 0.011 | 0.055 | 0.661 | 1.057 | 0.897 | 1.246 | 0.509 |
| R Superior Temporal Sulcus | 0.035 | 0.002 | -0.056 | -0.626 | 0.946 | 0.794 | 1.127 | 0.531 |

| ToMMo Social isolation FDR | Elastic net | | Logistic regression | | | | | |
|---|---|---|---|---|---|---|---|---|
| variable name | weight | *p*-value | coefficient | t-value | OR | CI Lower | CI Upper | *p*-value |
| age | -0.055 | 0.002 | -0.322 | -3.963 | 0.725 | 0.618 | 0.850 | 0.000 |
| sex | -0.402 | 0.000 | -0.594 | -4.327 | 0.552 | 0.422 | 0.723 | 0.000 |
| R Thalamus | 0.053 | 0.002 | 0.006 | 0.072 | 1.006 | 0.858 | 1.179 | 0.942 |

| | | | | | | | | |
|---|---|---|---|---|---|---|---|---|
| L Precentral Gyrus | 0.043 | 0.003 | -0.045 | -0.603 | 0.956 | 0.826 | 1.106 | 0.547 |
| L Posterior Transverse Collateral Sulcus | 0.050 | 0.003 | -0.035 | -0.522 | 0.965 | 0.845 | 1.102 | 0.602 |
| L Anterior Occipital Sulcus | 0.051 | 0.006 | -0.046 | -0.669 | 0.955 | 0.833 | 1.094 | 0.504 |
| R Long Insular Gyrus and Central Insular Sulcus | 0.040 | 0.009 | -0.140 | -1.943 | 0.870 | 0.755 | 1.001 | 0.052 |
| R Precuneus | -0.039 | 0.006 | -0.072 | -0.968 | 0.931 | 0.804 | 1.077 | 0.333 |
| R H-shaped Orbital Sulcus | 0.032 | 0.013 | 0.060 | 0.799 | 1.061 | 0.917 | 1.229 | 0.424 |

FDR: false discovery rate, OR: odds ratio, CI: confidence interval

Uncorrected

| UKB Social isolation | Elastic net | | Logistic regression | | | | | |
| --- | --- | --- | --- | --- | --- | --- | --- | --- |
| variable name | weight | *p*-value | coefficient | t-value | OR | CI Lower | CI Upper | *p*-value |
| age | -0.045 | 0.000 | -0.183 | -4.029 | 0.833 | 0.762 | 0.910 | 0.000 |
| sex | 0.138 | 0.000 | 0.245 | 2.986 | 1.278 | 1.088 | 1.501 | 0.003 |
| R Amygdala | 0.033 | 0.001 | 0.117 | 2.631 | 1.124 | 1.030 | 1.226 | 0.009 |
| L Cerebellar Cortex | -0.030 | 0.003 | -0.098 | -2.336 | 0.907 | 0.836 | 0.984 | 0.019 |
| R Putamen | 0.017 | 0.017 | 0.009 | 0.208 | 1.009 | 0.925 | 1.101 | 0.835 |
| L Thalamus | -0.025 | 0.004 | -0.121 | -2.638 | 0.886 | 0.810 | 0.969 | 0.008 |
| R Subcentral Gyrus | 0.018 | 0.018 | 0.023 | 0.518 | 1.023 | 0.937 | 1.117 | 0.605 |
| R Transverse Frontopolar Gyrus | -0.008 | 0.048 | 0.006 | 0.131 | 1.006 | 0.925 | 1.094 | 0.895 |
| R Ventral Posterior Cingulate Gyrus | 0.012 | 0.034 | 0.024 | 0.536 | 1.025 | 0.937 | 1.120 | 0.592 |
| L Cuneus | -0.021 | 0.006 | -0.038 | -0.612 | 0.963 | 0.852 | 1.088 | 0.541 |
| L Inferior Frontal Opercular Gyrus | -0.014 | 0.025 | 0.035 | 0.769 | 1.036 | 0.947 | 1.132 | 0.442 |
| L Inferior Frontal Orbital Gyrus | 0.019 | 0.015 | -0.038 | -0.879 | 0.963 | 0.885 | 1.048 | 0.380 |
| L Short Insular Gyrus | -0.031 | 0.004 | -0.119 | -2.549 | 0.888 | 0.810 | 0.973 | 0.011 |
| L Fusiform Gyrus | -0.021 | 0.011 | 0.048 | 1.100 | 1.049 | 0.963 | 1.143 | 0.271 |
| L Middle Occipital Gyrus | -0.011 | 0.036 | -0.044 | -0.925 | 0.957 | 0.873 | 1.050 | 0.355 |
| L Orbital Gyrus | 0.025 | 0.003 | 0.100 | 1.859 | 1.105 | 0.995 | 1.229 | 0.063 |
| R Orbital Gyrus | 0.033 | 0.000 | 0.060 | 1.165 | 1.062 | 0.960 | 1.176 | 0.244 |
| R Supramarginal Gyrus | -0.013 | 0.031 | -0.056 | -1.263 | 0.945 | 0.867 | 1.031 | 0.207 |
| R Subcallosal Gyrus | -0.021 | 0.017 | -0.052 | -1.271 | 0.950 | 0.877 | 1.028 | 0.204 |
| L Occipital Pole | 0.021 | 0.009 | 0.067 | 1.384 | 1.070 | 0.972 | 1.177 | 0.166 |
| L Calcarine Sulcus | -0.007 | 0.044 | -0.067 | -1.214 | 0.936 | 0.840 | 1.042 | 0.225 |
| L Central Sulcus | -0.016 | 0.020 | 0.016 | 0.374 | 1.016 | 0.935 | 1.103 | 0.708 |
| L Marginal Cingulate Sulcus | -0.020 | 0.012 | -0.042 | -0.996 | 0.959 | 0.884 | 1.041 | 0.319 |
| R Inferior Circular Insular Sulcus | 0.008 | 0.046 | -0.042 | -0.969 | 0.958 | 0.880 | 1.044 | 0.332 |
| L Superior Circular Insular Sulcus | 0.008 | 0.037 | 0.018 | 0.394 | 1.018 | 0.930 | 1.115 | 0.694 |
| R Posterior Transverse Collateral Sulcus | 0.017 | 0.028 | 0.013 | 0.329 | 1.013 | 0.936 | 1.097 | 0.742 |
| L Middle Frontal Sulcus | 0.016 | 0.033 | 0.036 | 0.896 | 1.037 | 0.958 | 1.122 | 0.370 |
| R Superior Frontal Sulcus | -0.011 | 0.044 | -0.061 | -1.464 | 0.941 | 0.867 | 1.021 | 0.143 |
| L Interparietal Sulcus | 0.018 | 0.034 | 0.059 | 1.446 | 1.061 | 0.979 | 1.150 | 0.148 |

| | | | | | | | | |
|---|---|---|---|---|---|---|---|---|
| L Lingual Gyrus | -0.012 | 0.040 | -0.082 | -1.861 | 0.921 | 0.845 | 1.004 | 0.063 |
| R Anterior Occipital Sulcus | -0.026 | 0.005 | -0.104 | -2.537 | 0.901 | 0.831 | 0.977 | 0.011 |
| L Lateral Orbital Sulcus | 0.015 | 0.037 | 0.015 | 0.357 | 1.015 | 0.937 | 1.099 | 0.721 |
| L Parieto-Occipital Sulcus | -0.010 | 0.042 | -0.056 | -1.203 | 0.946 | 0.863 | 1.036 | 0.229 |
| R Superior Temporal Sulcus | -0.033 | 0.001 | -0.101 | -2.280 | 0.904 | 0.829 | 0.986 | 0.023 |

| ToMMo Social isolation | Elastic net | | Logistic regression | | | | | |
|---|---|---|---|---|---|---|---|---|
| variable name | weight | *p*-value | coefficient | t-value | OR | CI Lower | CI Upper | *p*-value |
| age | -0.056 | 0.002 | -0.330 | -3.897 | 0.719 | 0.609 | 0.849 | 0.000 |
| sex | -0.398 | 0.000 | -0.585 | -4.166 | 0.557 | 0.423 | 0.734 | 0.000 |
| R Thalamus | 0.055 | 0.002 | 0.040 | 0.486 | 1.041 | 0.884 | 1.226 | 0.627 |
| L Cingulate Gyrus and Sulcus (Mid Anterior) | -0.029 | 0.022 | -0.178 | -2.364 | 0.837 | 0.722 | 0.970 | 0.018 |
| L Precentral Gyrus | 0.044 | 0.004 | -0.042 | -0.545 | 0.959 | 0.825 | 1.115 | 0.586 |
| L Superior Temporal Gyrus and Transverse Gyrus | -0.024 | 0.038 | 0.107 | 1.378 | 1.113 | 0.955 | 1.297 | 0.168 |
| L Anterior Circular Insular Sulcus | 0.027 | 0.035 | -0.012 | -0.158 | 0.988 | 0.856 | 1.142 | 0.874 |
| L Posterior Transverse Collateral Sulcus | 0.052 | 0.004 | -0.024 | -0.349 | 0.976 | 0.853 | 1.117 | 0.727 |
| L Anterior Occipital Sulcus | 0.053 | 0.006 | -0.045 | -0.640 | 0.956 | 0.832 | 1.098 | 0.522 |
| R Cingulate Gyrus and Sulcus (Mid Anterior) | -0.030 | 0.022 | -0.042 | -0.514 | 0.959 | 0.816 | 1.126 | 0.607 |
| R Middle Frontal Gyrus | 0.028 | 0.025 | 0.097 | 1.249 | 1.102 | 0.946 | 1.282 | 0.212 |
| R Long Insular Gyrus and Central Insular Sulcus | 0.044 | 0.009 | -0.115 | -1.489 | 0.892 | 0.766 | 1.037 | 0.137 |
| R Precuneus | -0.040 | 0.006 | -0.066 | -0.877 | 0.936 | 0.807 | 1.085 | 0.380 |
| R Superior Temporal Gyrus and Transverse Gyrus | -0.026 | 0.030 | -0.178 | -2.109 | 0.837 | 0.710 | 0.988 | 0.035 |
| R Middle Temporal Gyrus | -0.024 | 0.028 | 0.018 | 0.230 | 1.018 | 0.873 | 1.188 | 0.818 |
| R H-shaped Orbital Sulcus | 0.034 | 0.013 | 0.072 | 0.927 | 1.075 | 0.922 | 1.253 | 0.354 |

FDR: false discovery rate, OR: odds ratio, CI: confidence interval

### Supplementary Table 3

The optimized XGBoost parameters in each condition.

| UKB | $\alpha$ | $\lambda$ | $\gamma$ | colsample by tree | learning rate | max depth | n estimators | subsample |
|---|---|---|---|---|---|---|---|---|

| | | | | | | | | |
|---|---|---|---|---|---|---|---|---|
| Social isolation and loneliness | | | | | | | | |
| male | 1.0 | 8.0 | 2.5 | 0.653 | 0.028 | 5 | 650 | 0.627 |
| female | 3.0 | 5.5 | 1.0 | 0.552 | 0.044 | 3 | 800 | 0.681 |
| Smoking | | | | | | | | |
| male | 6.5 | 4.5 | 1.5 | 0.556 | 0.020 | 5 | 700 | 0.765 |
| female | 7.5 | 8.0 | 2.0 | 0.818 | 0.039 | 3 | 800 | 0.448 |
| Living alone | | | | | | | | |
| male | 5.5 | 3.5 | 2.0 | 0.724 | 0.027 | 6 | 600 | 0.561 |
| female | 7.0 | 4.5 | 5.0 | 0.937 | 0.025 | 5 | 700 | 0.718 |

| ToMMo | $\alpha$ | $\lambda$ | $\gamma$ | colsample by tree | learning rate | max depth | n estimators | subsample |
|---|---|---|---|---|---|---|---|---|
| Social isolation and loneliness | | | | | | | | |
| male | 8.0 | 7.5 | 3.5 | 0.918 | 0.012 | 5 | 850 | 0.302 |
| female | 7.0 | 4.5 | 4.0 | 0.709 | 0.023 | 5 | 650 | 0.399 |
| Smoking | | | | | | | | |
| male | 6.0 | 7.0 | 5.0 | 0.974 | 0.032 | 6 | 850 | 0.384 |
| female | 8.5 | 7.5 | 3.0 | 0.529 | 0.014 | 6 | 1000 | 0.685 |
| Living alone | | | | | | | | |
| male | 3.0 | 10.0 | 3.0 | 0.649 | 0.018 | 5 | 800 | 0.436 |
| female | 4.0 | 8.0 | 4.0 | 0.700 | 0.028 | 3 | 750 | 0.547 |

ToMMo; Tohoku Medical Megabank, UKB: UK Biobank

### Supplementary Table 4

Prediction metrics for male and female in training dataset in each condition.

| UKB | Before bias correction | | After bias correction | |
|---|---|---|---|---|
| | MAE | RMSE | MAE | RMSE |
| Social isolation and loneliness | | | | |
| male | 4.28 ± 0.076 | 5.29 ± 0.089 | 2.97 ± 0.059 | 3.72 ± 0.073 |
| female | 4.19 ± 0.080 | 5.20 ± 0.090 | 2.96 ± 0.067 | 3.71 ± 0.076 |
| Smoking | | | | |
| male | 4.32 ± 0.081 | 5.34 ± 0.097 | 2.92 ± 0.071 | 3.67 ± 0.089 |
| female | 4.25 ± 0.088 | 5.26 ± 0.097 | 3.03 ± 0.076 | 3.79 ± 0.087 |
| Living alone | | | | |
| male | 4.28 ± 0.083 | 5.30 ± 0.093 | 3.16 ± 0.067 | 3.96 ± 0.082 |
| female | 4.20 ± 0.064 | 5.21 ± 0.073 | 3.06 ± 0.059 | 3.84 ± 0.069 |

| ToMMo | Before bias correction | | After bias correction | |
|---|---|---|---|---|
| | MAE | RMSE | MAE | RMSE |
| Social isolation and loneliness | | | | |
| male | 4.52 ± 0.266 | 5.92 ± 0.365 | 3.67 ± 0.255 | 4.93 ± 0.344 |
| female | 4.56 ± 0.170 | 5.73 ± 0.216 | 3.83 ± 0.163 | 4.91 ± 0.209 |
| Smoking | | | | |
| male | 4.93 ± 0.426 | 6.30 ± 0.516 | 4.63 ± 0.419 | 5.98 ± 0.512 |
| female | 4.51 ± 0.178 | 5.67 ± 0.193 | 3.92 ± 0.171 | 4.99 ± 0.192 |
| Living alone | | | | |
| male | 4.49 ± 0.239 | 5.87 ± 0.281 | 3.91 ± 0.235 | 5.18 ± 0.283 |
| female | 4.55 ± 0.177 | 5.72 ± 0.213 | 3.41 ± 0.151 | 4.35 ± 0.183 |

These values represent the mean and standard deviation of the estimates obtained from 10-fold cross-validation during training. MAE, mean absolute error; RMSE, root mean square error; ToMMo, Tohoku Medical Megabank; UKB, UK Biobank

**Supplementary Figure 2.**

We standardized the IQ data measured in each database (UKB: 20016, ToMMo: 520130) and used them as the cognitive performance variable. We found a mild negative correlation between brain age delta and cognitive performance (UKB: $n = 31917$, $r = -0.077$, $p < 0.001$, ToMMo: $n = 6283$, $r = -0.095$, $p < 0.001$, blue: male, pink: female). Additionally, we conducted an analysis using a linear model with social isolation, loneliness, the interaction between social isolation and loneliness, standardized age, and gender (0 for male, 1 for female) as explanator
y variables to examine the effects of each on cognitive performance. Social isolation, loneliness, and their interaction all had negative effects on cognitive performance, and we found a statistically significant effect of the interaction in the UK Biobank dataset.

| IQ | UKB | | | ToMMo | | |
| --- | --- | --- | --- | --- | --- | --- |
| | β | t-value | p-value | β | t-value | p-value |
| LO | -0.023 | -1.07 | 0.28 | -0.073 | -1.66 | 0.09 |
| SI | -0.006 | -0.29 | 0.76 | -0.009 | -0.26 | 0.79 |
| LO:SI | -0.111 | -2.25 | 0.02 | -0.024 | -0.31 | 0.75 |
| Sex | 0.111 | 9.93 | < 0.001 | 0.06 | 2.44 | 0.014 |
| Age | -0.01 | -14.6 | < 0.001 | -0.01 | -6.86 | < 0.001 |

SI, social isolation; LO, loneliness; ToMMo, Tohoku Medical Megabank; UKB, UK.

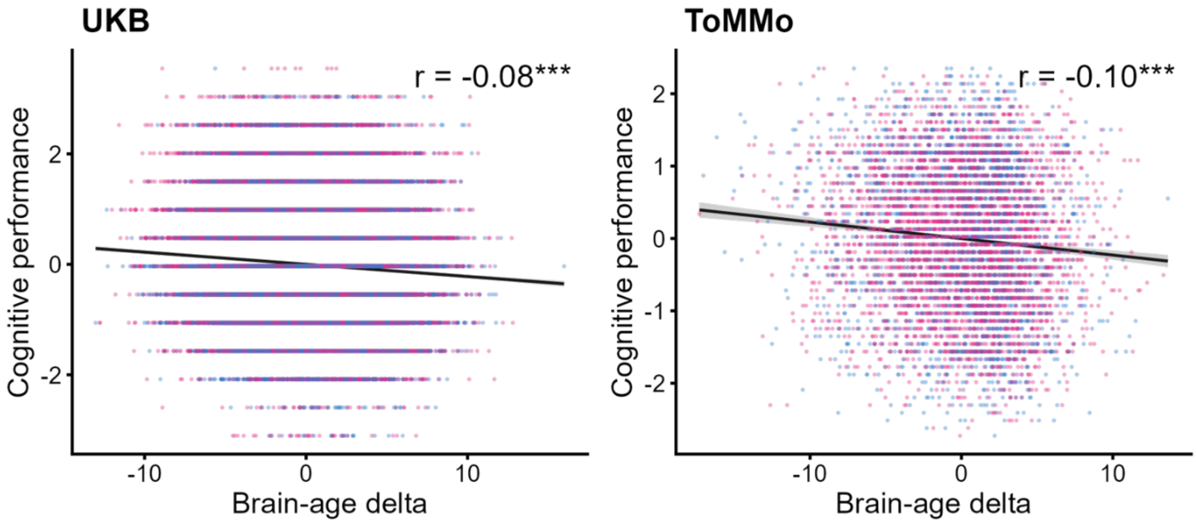
